# Modeling cefepime pharmacokinetics across species of various sizes

**DOI:** 10.64898/2026.12.11.773469

**Authors:** Gwendolyn M. Pais, Charles Christensen, Ronaldo Morales, Sean N. Avedissian, Sonya Tang Girdwood, Tomoyuki Mizuno, Marc H. Scheetz

## Abstract

**BACKGROUND:** Cefepime is a fourth generation cephalosporin widely used to treat serious Gram-negative infections in humans and animals. Understanding interspecies pharmacokinetic (PK) relationships is essential for translational bridging, dose extrapolation, and predicting drug exposure at difficult-to-access physiological sites. This study aimed to empirically determine the allometric exponent governing cefepime clearance across rats, pediatric and adult patients, and horses.

**METHODS:** Previously published cefepime PK data generated by our group in rats and humans and horse data from the literature were analyzed. Structurally identical compartmental models without allometric scaling were fitted separately for each species to estimate individual post-hoc clearance (CL) values. Additional analyses evaluated clearance normalized to the weighted mean body weight of the species, and to 70 kg. Individual clearances and body weights were log-transformed, and linear regression was used to estimate the allometric exponent. Model fit was assessed using the coefficient of determination (R²).

**RESULTS:** Mean individual post hoc cefepime clearance rates were 0.29, 3.1, 8.58, and 35.7 L/h in rats, pediatric patients, adults, and horses, respectively. Corresponding weight-normalized clearances were 0.94, 0.28, 0.10, and 0.07 L/h/kg in non-allometrically scaled analyses. Allometrically scaled clearance values were similar to those obtained without scaling. The empirically derived clearance exponent was 0.65 (R^2^=0.90), closer to the conventional two-thirds power relationship (0.66) than the three-quarters relationship (0.75).

**CONCLUSION:** These findings empirically support the use of an allometric exponent for scaling cefepime clearance across species.

---

Cefepime is a fourth-generation cephalosporin widely used to treat severe Gram-negative bacterial infections, including sepsis. Its broad-spectrum activity, and well characterized pharmacokinetics (PK) support its use in adult and pediatric clinical practice (1). Cefepime has also been studied in several animal species, including rodents, rabbits, dogs, monkeys, and horses (2–8).

Interspecies PK scaling is essential for preclinical-to-clinical translation and dose optimization. Species-specific physiology, particularly renal clearance and metabolism, complicates extrapolation. Allometric scaling relates physiological and PK parameters to body size and is widely used to predict drug clearance and guide dose selection (9, 10). Clearance commonly follows a power-law relationship with body weight, with an exponent of approximately 0.75 for many compounds, whereas volume of distribution is generally assumed to increase proportionally with body weight (11).

Despite cefepime’s extensive clinical and preclinical use, important gaps remain in translating exposure–toxicity relationships across species, particularly for neurotoxicity. This study aimed to empirically determine the allometric exponent describing cefepime clearance across rats, humans, and horses using comparable structural PK models.

Previously published cefepime PK data were obtained from healthy male Sprague Dawley rats (n=11 (3), n=4 (7)), hospitalized pediatric patients (n=36) (12), hospitalized adults with febrile neutropenia (n=9) (13), and healthy horses (n=6) (4) (Table S1). Intravenous cefepime regimens included 150 mg/kg daily over 2 min for 4 days (3) or a single bolus of 28, 89, 200 or 386 mg/kg in rats (7), 50 mg/kg (maximum 2 g) every 8 or 12 h over 30 minutes for 2 days in pediatric and adult patients, respectively; and a single 2.2 mg/kg bolus in horses. Individual concentration–time data from Avedissian et al. were available in-house, mean concentration–time data from Forgue et al. were obtained from the literature. In total, 715 cefepime concentrations were available: 98 from rats, 511 from pediatric patients (2 months–18 years), 93 from adults, and 13 from horses. Body weights ranged from 0.259-0.332 kg in rats, 3.5–75 kg in pediatric patients, 69.3–94.4 kg in adults, and 410–573 kg in horses.

This study was a secondary analysis of published PK data; no new animal experiments or human recruitment were conducted.

Separate two-compartment population PK models were fitted to each dataset using Monolix 2024R1 and Simulx 2024R1 (Simulations Plus, Antony, France). Models were first fitted without a weight effect on clearance and then with body weight incorporated using a fixed exponent of 0.66 (14):

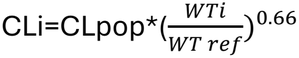

where CLi is individual clearance and CLpop is typical clearance at the reference body weight (WTref). The reference weight was either the observation-weighted geometric mean body weight, or 70 kg (15). Body weight was also included as a covariate on central volume of distribution, with an exponent of 1.

Interindividual variability was modeled exponentially. Variability was included on clearance in rats and on clearance, central volume of distribution, intercompartmental clearance, and peripheral volume of distribution in humans and horses. Residual error models were selected using the -2 log-likelihood, Bayesian Information Criterion, goodness-of-fit plots, and visual predictive checks (16, 17).

Because individual horse concentrations and weights were unavailable, clearance was estimated from mean concentration data and used to simulate 1,000 horses with uniformly distributed body weights between 410 and 573 kg, consistent with the reported range for Quarter Horse–type horses (4). Clearance was also simulated in 1,000 individuals for each rat, pediatric, and adult dataset using the respective model estimates and log-normal body-weight distributions.

Model-derived and simulated individual clearance estimates ;ere plotted against body weight in GraphPad Prism 10 (Boston, MA, USA). Log-transformed clearance was regressed against log-transformed body weight to estimate the empirical allometric exponent (slope); model fit was assessed using R². A sensitivity analysis was performed by replacing the Avedissian rat dataset with the Forgue (7) rat dataset.

The final two-compartment population PK models incorporated exponential between-subject variability on clearance in rats and on all PK parameters in humans and horses. A proportional residual error model was used for rats, whereas combined proportional and additive residual error models was used for humans and horses.

Without allometric scaling, typical cefepime clearance was 0.29, 1.96, 8.26, and 35.69 L/h in rats, pediatric patients, adults, and horses, respectively (Table 1). These estimates correspond to posthoc mean individual clearances of 0.29, 3.1, 8.58, and 35.7 L/h, respectively. Using median body weights of 0.31, 11.2, 85.2, and 500 kg, weight-normalized clearance was 0.94, 0.275, 0.10, and 0.07 L/h/kg, respectively.

**Table 1.** Population PK parameter estimates from the individual models.

| Population parameters | Without allometry |  |  |  | With allometry to weighted means |  |  |  | With allometry to 70 kg |  |  |  |
|  | Rats(3) | Pediatric patients(12) (<18 years) | Adults(13) | Horses(4) | Rats(3) | Pediatric patients(12) (<18 years) | Adults(13) | Horses(4) | Rats(3) | Pediatric patients(12) (<18 years) | Adults(13) | Horses(4) |
|---|---|---|---|---|---|---|---|---|---|---|---|---|
| CL_pop (L/h) | 0.29 | 1.96 | 8.26 | 35.69 | 0.26 | 1.86 | 8.26 | 35.69 | 9.5* | 6.53* | 7.46* | 9.77* |
| Allometric exponent for body weight on CL |  |  |  |  | 0.66 | 0.66 | 0.66 | 0.66 | 0.66 | 0.66 | 0.66 | 0.66 |
| V1_pop (L) | 0.19 | 2.07 | 13.03 | 34.1 | 0.19 | 2.12 | 13.1 | 34.1 | 43.92** | 13.95** | 11.53** | 4.76** |
| Allometric exponent for body weight on V1 |  |  |  |  | 1 | 1 | 1 | 1 | 1 | 1 | 1 | 1 |
| Q_pop (L/h) | 0.091 | 2.26 | 7.63 | 60.43 | 0.11 | 1.94 | 7.74 | 60.43 | 0.11 | 2.09 | 7.02 | 60.48 |
| V2_pop (L) | 10.6 | 1.87 | 10.46 | 25.36 | 16.93 | 1.67 | 10.52 | 25.36 | 16.1 | 1.73 | 10.45 | 25.54 |

CL\_pop, the typical systemic elimination clearance of the drug from the central compartment; V1\_pop, the typical volume of distribution of the central compartment; Q\_pop, the typical rate of drug transfer between the central compartment and the peripheral compartment;V2\_pop, the typical volume of distribution of the peripheral tissue compartment; \*L/h/70 kg; \*\*L/70 kg

Regression of log-transformed clearance against log-transformed body weight yielded an exponent of 0.645 (R² = 0.89, 95% CI, 0.586-0.705; Figure 1a). Using simulated data, the exponent was 0.63 (R² = 0.90; Figure 1d).

**Figure 1.**
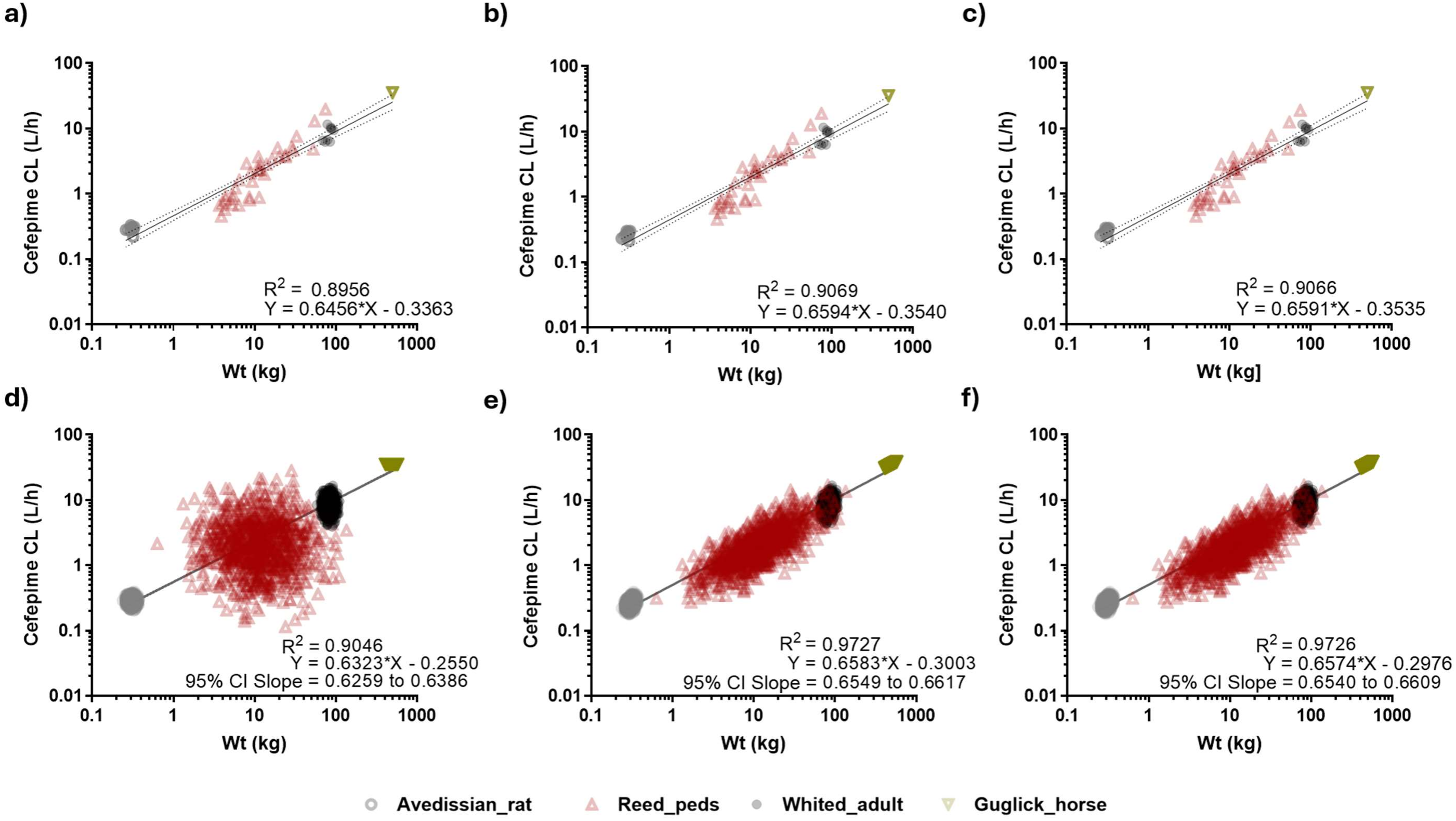
Cefepime clearance scales with body weight and follows the 2/3^rd^ power law. Cefepime clearance across species estimated from observed data (a-c) and simulated in 1,000 individuals per dataset (d–f). For both analyses, clearance estimates from the base 2-compartment model without allometric scaling were log-transformed and plotted against log-transformed body weight to derive the allometric scaling exponent (a and d). Linear regression yielded slopes of 0.65 (R^2^ = 0.895) for observed data and 0.63 (R^2^ = 0.90) for simulated data. Clearance estimates incorporating an allometric exponent of 0.66 were normalized to either the weighted geometric mean body weight of each dataset (b and e) or a standard body weight of 70 kg (c and f). Banded areas represent the 95% confidence intervals of the regression lines. **Abbreviations:** CL, clearance; WT, body weight

When clearance was scaled using an exponent of 0.66 and normalized to the observation-weighted geometric mean body weight, population clearance estimates were 0.26, 1.86, 8.26, 35.69 L/h in rats, pediatric patients, adults and horses, respectively (Table 1). Regression yielded an exponent of 0.659 (R²=0.90; Figure 1b), compared with 0.658 (R²=0.97; Figure 1e) using simulated data.

When clearance was normalized to 70 kg, population estimates were 9.5, 6.53, 7.46 and 9.77 L/h, respectively (Table 1). Species-level between subject variability in clearance was 11.7%, 49%, 22% and 0. 2%, respectively. Regression yielded an exponent of 0.659 (R²=0.906; Figure 1c) compared with 0.657 (R²=0.97; Figure 1f) using simulated data. Replacing the Avedissian rat dataset with the Forgue dataset increased the empirically derived exponent to 0.741 (R²=0.99).

We empirically derived a cefepime clearance exponent of approximately 0.65 across rats, pediatric and adult humans, and horses, rather than simply compiling clearance values reported in separate studies. This estimate was close to the conventional two-thirds power relationship.

Published allometric exponents for cefepime clearance range from 0.72, derived from neonatal foals and adult dogs (2), to 0.84, derived from dogs, calves, foals, and horses (18). Together with our estimates of 0.65 and 0.74 using alternative rat datasets, this suggests that the exponent depends on dataset and species selection. Differences from the previously reported cefepime exponent of 0.72 may reflect dataset composition, species representation, or methods. Thus, a single fixed exponent should not necessarily be assumed for every extrapolation.

The estimated clearance values were consistent with previously published cefepime PK data across rats, children, adults and horses (2, 4, 12, 13). Cefepime is predominantly eliminated unchanged through glomerular filtration (19). Glomerular filtration rate (GFR), commonly estimated using creatinine clearance, has been reported to scale with an exponent of approximately 0.69 across mammalian species (14). Given cefepime’s predominant renal elimination, its clearance scaling is consistent with the reported relationship between body weight and renal function. Our estimate was closer to the historic two-thirds power relationship than to the commonly used exponent of 0.75 (9, 20). However, the estimate was sensitive to rat dataset selection, indicating that investigators projecting clearance to an unstudied species should consider the uncertainty associated with the exponent, including a range of approximately 0.66 to 0.75.

After normalization to 70 kg, population clearance estimates varied across species, particularly among pediatric patients (Table 1). Nevertheless, individual clearance estimates were broadly consistent with published cefepime PK data (2). Mean weight-normalized cefepime clearance was higher in pediatric patients than in adults (0.275 versus 0.10 L/h/kg, respectively), consistent with previously reported values (0.186 versus 0.09 L/h/kg) (12). However, after normalization to 70 kg using allometric scaling, pediatric patients had lower clearance than adults. Body weight alone may therefore not explain pediatric–adult differences in cefepime clearance. Age-related physiological factors, including renal maturation in younger children, may also contribute. Because maturation was not explicitly incorporated into the models, its contribution cannot be established.

Some limitations should be considered. First, the number of species and the available body-weight ranges may constrain the precision and generalizability of the estimated exponent (21). Second, the horse dataset included mean concentration data rather than individual observations, limiting characterization of interindividual variability. Simulation cannot replace additional empirical data (22). Finally, body weight alone may not fully explain interspecies differences in clearance; renal injury, age-related maturation, and disease status may also contribute.

Because cefepime clearance scaled predictably across species, exposures in animal models can be anchored to clinically relevant human exposures. This is particularly useful when direct human sampling is unethical or impractical, such as measuring cefepime concentrations in cerebrospinal fluid or brain tissue. Such models can support cross-species extrapolation of PK and toxicodynamic relationships (23). Assuming equivalent daily exposure (AUC), a human-equivalent rat dose can be estimated as:

Dose_human=Dose_rat×(WT_rat/WT_human)^b

where b is the allometric exponent for clearance. Using this relationship, the exposure from 2 g every 8 h (6 g/day) in a 70-kg adult would correspond to approximately 335–550 mg/kg/day in a 0.3-kg rat (b = 0.75 and 0.66, respectively). This allows rat studies of cefepime neurotoxicity, including measurements in cerebrospinal fluid and brain tissue, to be tied to clinically relevant exposures.

In conclusion, the empirically derived cefepime clearance exponent of approximately 0.65 was close to the conventional two-thirds power relationship. However, sensitivity to rat dataset selection emphasizes the importance of representative cross-species data when deriving empirical scaling factors. These findings support allometric scaling as a useful framework for cefepime PK extrapolation while highlighting the need to consider species composition, body-weight distribution, and renal physiology when translating exposure and potential toxicity across species.

---

**Supplemental Table S1:** Population demographics.

|  | **Avedissian_ rat** | **Reed_ peds** | **Whited_ adults** | **Guglick_ horse** |
|---|---|---|---|---|
| n | 11 | 36 | 9 | 6 |
| Male (n, %) | 11 (100) | 20 (56) | 5 (56) | 2 (33) |
| Body weight (kg, mean ± SD, range) | 0.3 | 16 ± 16 | 69-94 | 500 (410-573) |
| Cockroft-Gault eCrCL (mL/min, range) | NA | Normal renal function for age | 108-220 | NA |
| Age (mean ± SD or range) | 10 ± 0 weeks |  | 33-65 y | 4 – 17 y |
| Age for study group (mean ± SD) |  |  |  |  |
| 2-6 mo (n=8) |  | 3.6 ± 1.3 mo |  |  |
| 6-24 mo (n=13) |  | 11.4 ± 4.1 mo |  |  |
| 2-6 y (n=6) |  | 3.1 ± 0.8 y |  |  |
| 6-12 y (n=6) |  | 8.5 ± 1.7 y |  |  |
| >12 y (n=4) |  | 14.1 ± 2 y |  |  |
| Cefepime dose | 150 mg/kg/day iv bolus over 2 min q24h for 4 days (=1.5 g single dose in humans) | 50 mg/kg – 2 g iv infusion over 30 min q8h | 2 g iv infusion over 30 min q8h according to CrCL estimates | 2.2 mg/kg iv bolus q8h |
| Cefepime concentrations (n) | 98 | 511 | 93 | 13 |
| Population characteristic | healthy | Hospitalized patients with bacterial infections | Febrile, neutropenic, received chemotherapy or high-dose chemotherapy followed by a hematopoietic cell transplant | healthy |

Abbreviations: SD, standard deviation; min, minutes; iv, intravenous.; NA, not available

## Acknowledgements

The authors thank Dr. Patrick Kiel for providing the deidentified febrile neutropenia patient data.

## Transparency declarations

The authors declare no relevant conflicts of interest.

## REFERENCES

1. Pais GC, J; Barreto, EF; Stitt, G; Downes, KJ; Alshaer, MH; Lesnicki, E; Panchal, V; Bruzzone, M; Bumanglag, AV; Burke, SN; Scheetz, MH. 2022. Clinical Pharmacokinetics and Pharmacodynamics of Cefepime. Clin Pharmacokinet doi:10.1007/s40262-022-01137-y.

2. Gardner SY, Papich MG. 2001. Comparison of cefepime pharmacokinetics in neonatal foals and adult dogs. Journal of Veterinary Pharmacology and Therapeutics 24:187–192.

3. Avedissian SN, Pais G, Joshi MD, Rhodes NJ, Scheetz MH. 2019. A Translational Pharmacokinetic Rat Model of Cerebral Spinal Fluid and Plasma Concentrations of Cefepime. mSphere 4.

4. Guglick MA, MacAllister CG, Clarke CR, Pollet R, Hague C, Clarke JM. 1998. Pharmacokinetics of cefepime and comparison with those of ceftiofur in horses. Am J Vet Res 59:458–63.

5. Tanaka A, Takechi K, Watanabe S, Tanaka M, Suemaru K, Araki H. 2014. Convulsive liability of cefepime and meropenem in normal and corneal kindled mice. Antimicrob Agents Chemother 58:4380–3.

6. Tsai YH, Bies M, Leitner F, Kessler RE. 1990. Therapeutic studies of cefepime (BMY 28142) in murine meningitis and pharmacokinetics in neonatal rats. Antimicrob Agents Chemother 34:733–8.

7. Forgue ST, Shyu WC, Gleason CR, Pittman KA, Barbhaiya RH. 1987. Pharmacokinetics of the novel cephalosporin cefepime (BMY-28142) in rats and monkeys. Antimicrob Agents Chemother 31:799–804.

8. Gerber CM, Cottagnoud M, Neftel K, Tauber MG, Cottagnoud P. 2000. Evaluation of cefepime alone and in combination with vancomycin against penicillin-resistant pneumococci in the rabbit meningitis model and in vitro. J Antimicrob Chemother 45:63–8.

9. Kleiber M. 1947. Body size and metabolic rate. Physiol Rev 27:511–41.

10. Anonymous. 2005. Guidance for Industry. Estimating the Maximum Safe Starting Dose in Initial Clinical Trials for Therapeutics in Adult Healthy Volunteers. U.S. Department of Health and Human Services. Food and Drug Administration. Center for Drug Evaluation and Research (CDER). https://www.fda.gov/media/72309/download.

11. van Valkengoed DW, Krekels EHJ, Knibbe CAJ. 2025. All You Need to Know About Allometric Scaling: An Integrative Review on the Theoretical Basis, Empirical Evidence, and Application in Human Pharmacology. Clin Pharmacokinet 64:173– 192.

12. Reed MD, Yamashita TS, Knupp CK, Veazey JM, Jr., Blumer JL. 1997. Pharmacokinetics of intravenously and intramuscularly administered cefepime in infants and children. Antimicrob Agents Chemother 41:1783–7.

13. Whited L, Grove M, Rose D, Rhodes NJ, Scheetz MH, O’Donnell JN, Neeb J, Thoele K, Jones DR, Lowe C, Moore D, Kiel PJ. 2016. Pharmacokinetics of Cefepime in Patients with Cancer and Febrile Neutropenia in the Setting of Hematologic Malignancies or Hematopoeitic Cell Transplantation. Pharmacotherapy 36:1003–10.

14. Boxenbaum H. 1982. Interspecies scaling, allometry, physiological time, and the ground plan of pharmacokinetics. J Pharmacokinet Biopharm 10:201–27.

15. Holford NH. 1996. A size standard for pharmacokinetics. Clin Pharmacokinet 30:329–32.

16. Liu J, Neely M, Lipman J, Sime F, Roberts JA, Kiel PJ, Avedissian SN, Rhodes NJ, Scheetz MH. 2020. Development of Population and Bayesian Models for Applied Use in Patients Receiving Cefepime. Clin Pharmacokinet 59:1027–1036.

17. Wang Y, Jadhav PR, Lala M, Gobburu JV. 2012. Clarification on precision criteria to derive sample size when designing pediatric pharmacokinetic studies. J Clin Pharmacol 52:1601–6.

18. Taverne FJ, van Geijlswijk IM, Heederik DJ, Wagenaar JA, Mouton JW. 2016. Modelling concentrations of antimicrobial drugs: comparative pharmacokinetics of cephalosporin antimicrobials and accuracy of allometric scaling in food-producing and companion animals. BMC Vet Res 12:185.

19. Barbhaiya RH, Forgue ST, Gleason CR, Knupp CA, Pittman KA, Weidler DJ, Martin RR. 1990. Safety, tolerance, and pharmacokinetic evaluation of cefepime after administration of single intravenous doses. Antimicrob Agents Chemother 34:1118– 22.

20. Chappell WRaM, J. 1991. Extrapolation of toxicological and pharmacological data from animals to humans, p 116, Advances in Drug Research, vol 20. Academic Press, San Diego.

21. Huang Q, Riviere JE. 2014. The application of allometric scaling principles to predict pharmacokinetic parameters across species. Expert Opin Drug Metab Toxicol 10:1241–53.

22. Sinha J, Al-Sallami HS, Duffull SB. 2019. Choosing the Allometric Exponent in Covariate Model Building. Clin Pharmacokinet 58:89–100.

23. Pais GM, Lesnicki E, Marianski S, Valdez K, Gibson Z, Christopher J, Lepard K, Gilchrist A, Mizuno T, Scheetz MH. 2026. Elevated hippocampal and cortical cefepime concentrations correlate with seizures in an acute kidney injury rat model. Antimicrob Agents Chemother doi:10.1128/aac.01005-25:e0100525.

